# Preclinical development of IN-002, a shelf-stable, inhaled biologic effective against RSV infections even at peak viral titer

**DOI:** 10.64898/2026.12.21.775807

**Authors:** Morgan D. McSweeney, Sarhad Alnajjar, Ellen Farmer, Lakshmi Botta, Karissa Bueller, Madison Card, Limei Shen, Brian Farrer, Raymond Pickles, Thomas Moench, Samuel K. Lai

**Affiliations:** Inhalon Biopharma, Research Triangle Park, NC 27707, USA; Lambcure LLC, Portland, Oregon, 97232, USA; Division of Pharmacoengineering and Molecular Pharmaceutics, Eshelman School of Pharmacy, University of North Carolina-Chapel Hill, Chapel Hill, NC, 27599, USA; Department of Microbiology & Immunology, School of Medicine, University of North Carolina at Chapel Hill, Chapel Hill, NC, 27599, USA

## Abstract

Respiratory syncytial virus (RSV) remains a leading cause of bronchiolitis and hospitalization in infants and high-risk populations, yet no approved treatment exists for infected individuals. RSV spreads through a continuous cycle of apical infection and shedding that concentrates progeny virions in airway mucus, a pathophysiology well suited to inhaled therapy. IN-002 is an inhalable neutralizing tetra-Fab mAb with picomolar potency. In neonatal lambs infected with human RSV and treatment initiated only at peak lung viral titers, nebulized IN-002 reduced infectious virus in lung tissue and bronchial alveolar lavage fluid by >5,000-fold within 3 days, and improved gross lesions scores and histopathology to levels approaching those in uninfected animals over the same time frame. Importantly, IN-002 remains stable for at least 12 months at room temperature, and retains full activity after nebulization with a handheld vibrating mesh nebulizer. A 14-day GLP inhalation toxicology study in rats identified no test article-related adverse effects, supporting clinical development of IN-002 for RSV.

## Introduction

Respiratory syncytial virus (RSV) is the leading cause of lower respiratory tract infections (LRTIs), bronchiolitis and hospitalization in young children [1, 2]. Indeed, an estimated 2 million children under five seek medical care for RSV infections, with roughly 2-3% of cases i.e., 40,000-60,000 children, progressing to hospitalization in the U.S. each year [3]. This equates to ∼20% of all hospital admissions and ∼18% of all emergency department visits for infants each year between November and April [3]. RSV also causes major morbidity and mortality in higher risk adults, such as the elderly and the immunocompromised [4–9]. Despite the recent approval of RSV vaccines for the elderly and expectant mothers as well as monoclonal antibody (mAb)-based prophylaxes for infants, there continues to be a need for safe and effective treatment options, particularly considering the pervasive vaccine hesitancy as well as those experiencing breakthrough infections.

An often underappreciated pathophysiology of RSV is the predominant if not exclusive infection of the airway epithelium through uptake at the apical membrane, as well as the predominant shedding of progeny viruses by infected cells back into the apical airway mucus (AM) lining the conducting airways [10]. Indeed, there was no productive infection when virions are inoculated at the basal membranes of well-differentiated polarized airway epithelium grown at the air-liquid interface, and there was minimal spread of the infection when an inhibitory concentration of neutralizing mAb was maintained on the apical surface, indicating minimal direct cell-to-cell transfer of infectious virions [10]. This implies the spread of RSV from the upper through lower respiratory tracts reflects a continuous cycle of apical infection and apical shedding, with cell-free virions concentrated in AM. Such pathophysiology, a hallmark of many other respiratory viruses including influenza [11], human metapneumovirus [12], SARS-CoV-2 [13], SARS-CoV-1 [14], and NL63 and HKU1 coronaviruses [15–18], suggests that direct delivery of virion-acting antiviral agents to the respiratory tract through inhaled dosing should effectively intervene in the viral life cycle [19, 20].

We also note that many small molecule antivirals that previously advanced into late stage development failed due to toxicity concerns, particularly in infants, that are difficult to detect in preclinical studies and early phase clinical trials. In contrast, antiviral mAbs offer an outstanding track record of safety, having been used in millions of infants over the past two decades, and anti-RSV antibodies are the primary mediator of effective protection against severe RSV by both passive immunization and active vaccination. This motivated us to pursue direct inhaled dosing of antiviral mAbs for treating established RSV infections. Here we report the preclinical development of IN-002, a shelf-stable, potent neutralizing mAb that can be stably nebulized, exhibits exceptional therapeutic activity in the neonatal lamb RSV model, and shows an excellent safety profile in GLP inhalation toxicology study.

## Results

### Engineering IN-002, a shelf-stable potent neutralizing mAb against RSV-F

IN-002 is a tetraFab mAb based on the sequence of motavizumab. It is comprised of a total of 4 Fabs, which is formed by fusing an additional motavizumab Fab to the N-terminus of each motavizumab heavy chain via flexible glycine-serine linkers (G_4_S)_6_, with a human IgG1 Fc region containing the canonical hinge and CH2–CH3 domains (**Figure 1A**). This molecular architecture is designed to preserve the parental motavizumab binding interface while increasing functional avidity. The hinge cysteines (Cys487 and Cys490) form inter-heavy-chain disulfides that stabilize Fc dimerization, while additional intra- and inter-chain disulfides stabilize the four Fab domains in the expected tetraFab configuration.

**Figure 1.**
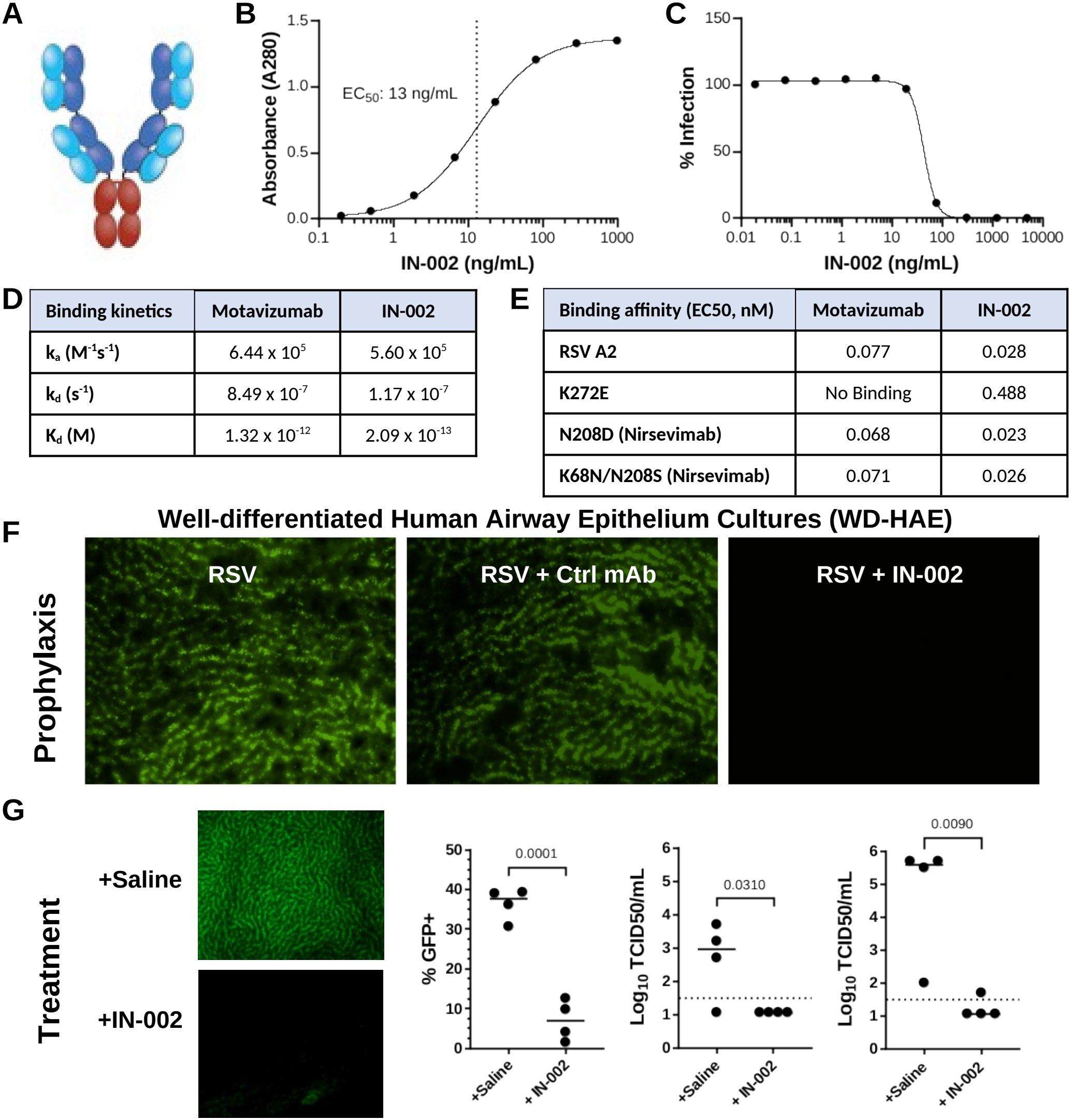
Design and *in vitro* characterization of IN-002. **(A)** Schematic of IN-002, comprising a motavizumab IgG with additional motavizumab Fab tethered to the N-terminus of each heavy chain via flexible peptide linkers, creating a mAb with total of four antigen-binding sites. **(B)** ELISA binding of IN-002 against recombinant RSV A2 F protein; the dotted line marks the fitted EC50. **(C)** Neutralization of recombinant GFP-expressing RSV A2 by IN-002 in LLC-MK2 cells, expressed as percentage of fluorescence intensity relative to untreated control**. (D)** Surface plasmon resonance kinetic parameters (ka, kd, KD) for motavizumab and IN-002 binding to RSV F protein. **(E)** ELISA-based apparent binding affinities (EC50, nM) of motavizumab and IN-002 against wild-type RSV A2 and three antibody-escape variants by ELISA. Motavizumab showed no measurable binding to the K272E escape variant. **(F)** RSV expressing GFP was pre-incubated for 1 h with IN-002, control IgG or with vehicle, then applied to the apical surface of well-differentiated human airway epithelial (WD-HAE) cultures. Fluorescence images were acquired 3 days later. **(G)** RSV expressing GFP was inoculated with WD-HAE cultures, followed by apical addition of IN-002 or saline 24 hrs later. Infection was then assessed three days later as the proportion of GFP-positive cells (left) and as infectious progeny titers recovered from the cultures (centre and right). Each data point represents an individual culture, horizontal bars are group means, and the dotted line marks the limit of detection.

IN-002 exhibited the expected biochemical and biophysical properties of this design (**Figure 1A**). SEC-HPLC showed >98% monomer with ≤1% high-molecular-weight species (HMWS), and reduced/non-reduced CE-SDS confirmed intact heavy and light chains at the correct stoichiometry. The theoretical composition of four light chains and two heavy chains corresponds to a calculated mass of ∼244 kDa, which was experimentally confirmed by intact LC-MS (observed 247,222 Da, consistent with two N-linked glycans at heavy-chain residue N558). Reduced LC-MS resolved the ∼23 kDa light and ∼77 kDa heavy chains, again confirming the expected stoichiometry and all 26 predicted disulfide linkages. Post-translational modification profiling identified low-level methionine oxidation and asparagine deamidation, consistent with normal antibody heterogeneity. Circular dichroism spectroscopy revealed a β-sheet–dominant secondary structure (49.6% β-sheet, 3.9% α-helix, 10.4% turn, 36.1% coil), characteristic of well-folded IgG molecules. Together, these orthogonal methods verified correct folding, covalent assembly, and initial structural stability of IN-002.

We next evaluated the binding and unbinding rates of IN-002 to RSV-F using surface plasmon resonance and ELISA, as well as the neutralization potency by microneutralization assay and in well-differentiated human airway epithelial (WD-HAE) cultures. IN-002 bound recombinant RSV A2 F protein with an EC50 of 13.08 ng/mL (95% CI 12.07–14.18; Figure 1B) and neutralized recombinant GFP-expressing RSV A2 with an IC50 of 29 ng/mL (Figure 1C). We found IN-002 exhibited sub-picomolar affinity for RSV F protein, with dissociation constants in the 10⁻¹³ M range, ∼7-fold slower unbinding and overall greater affinity than the parental motavizumab IgG (**Figure 1D**). We next proceeded to evaluate the binding affinity of IN-002 against different RSV-F proteins, including the only known escape variant to motavizumab, K272E. In sharp distinction to the IgG form of motavizumab, IN-002 maintained potent binding even to K272E, with EC50 values of 0.488 nM. IN-002 also retained potent binding to potential nirsevimab escape variants, with EC50 values of 0.023 nM against the nirsevimab N208D variant, and 0.026 nM against the K68N/N208S double variant (Figure 1E). These results suggest that IN-002’s tetraFab architecture preserves broad binding activity across known escape variants of both motavizumab and nirsevimab, perhaps due to increased avidity [21].

We next evaluated IN-002 in well-differentiated human airway epithelial (WD-HAE) cultures grown at the air-liquid interface, which generates highly polarized epithelium that strongly recapitulates the key hallmarks of human airways, including mucin secretion and actively beating cilia. Not surprisingly, RSV pre-incubated with IN-002 and then applied to the apical surface of WD-HAE cultures produced little to no detectable infection three days later, in contrast to cultures inoculated with virus alone (Figure 1F). IN-002 applied to WD-HAE cultures with established RSV infections also effectively halted the spread of RSV infections, as reflected by not only a marked reduction of RSV infected cells but also greatly reduced viral titers found in apical washes (Figure 1G).

To facilitate broad adoption with minimal access and supply chain barriers, it is highly advantageous for a product to be shelf stable for at least a year without necessitating the need for cold-chain storage, a notorious challenge for most biologics. We therefore evaluated the storage stability of IN-002 drug product. IN-002 showed no appreciable aggregation or degradation through 12 months at either 5 °C or 25 °C: SEC-HPLC monomer content remained between 97% and 100% across these timepoints, potency by binding ELISA was unchanged, sub-visible particulate counts remained low, and no visible particulates were observed (Supplementary Table 1). Stability was likewise retained through five freeze/thaw cycles, with no change in monomer content or potency (Supplementary Table 2). IN-002 therefore shows good structural and functional stability for at least 12 months under both refrigerated and room-temperature storage, supporting clinical use without reliance on cold chain for storage and distribution.

### IN-002 can be stably nebulized using a handheld vibrating mesh nebulizer while retaining full physical and functional stability

The deposition of inhaled aerosol particles along different regions of the respiratory tract is primarily determined by the aerodynamic particle size distribution (APSD) of the generated aerosols, where larger aerosol particles typically deposit in the upper airways and smaller aerosol particles generally travel deeper into the lower respiratory tract. We thus generated aerosols of IN-002 through the use of a commercially available handheld vibrating mesh nebulizer, and analyzed the APSD of the resulting aerosols using a Copley Next Generation Impactor. We tested nebulization of IN-002 across a range of concentrations, from the intended clinical formulation of ∼33 mg/mL down to ∼10 mg/mL (Figure 2A). At the highest IN-002 concentration, the generated aerosols exhibited a Mass Median Aerodynamic Diameter (MMAD) of 4.2 ± 0.4 µm, a Geometric Standard Deviation (GSD) of 1.66 ± 0.02, and a fine particle fraction (FPF) of 61.6% ± 7.1% (Figure 2B). These APSD parameters are consistent with what we have previously demonstrated for IN-006 (MMAD of 5.3 ± 0.2 µm with a GSD of 2.1 ± 0.3 at 30 mg/mL) that was advanced into clinical development and verified to achieve effective delivery to all parts of the respiratory tract [22], suggesting that aerosolized IN-002 will likely achieve sufficient distribution to both the lower and upper respiratory tracts. We saw no appreciable change in the APSD as the concentration of IN-002 was reduced to as low as 10 mg/mL, underscoring the flexibility in tuning the inhaled dose administered.

**Figure 2.**
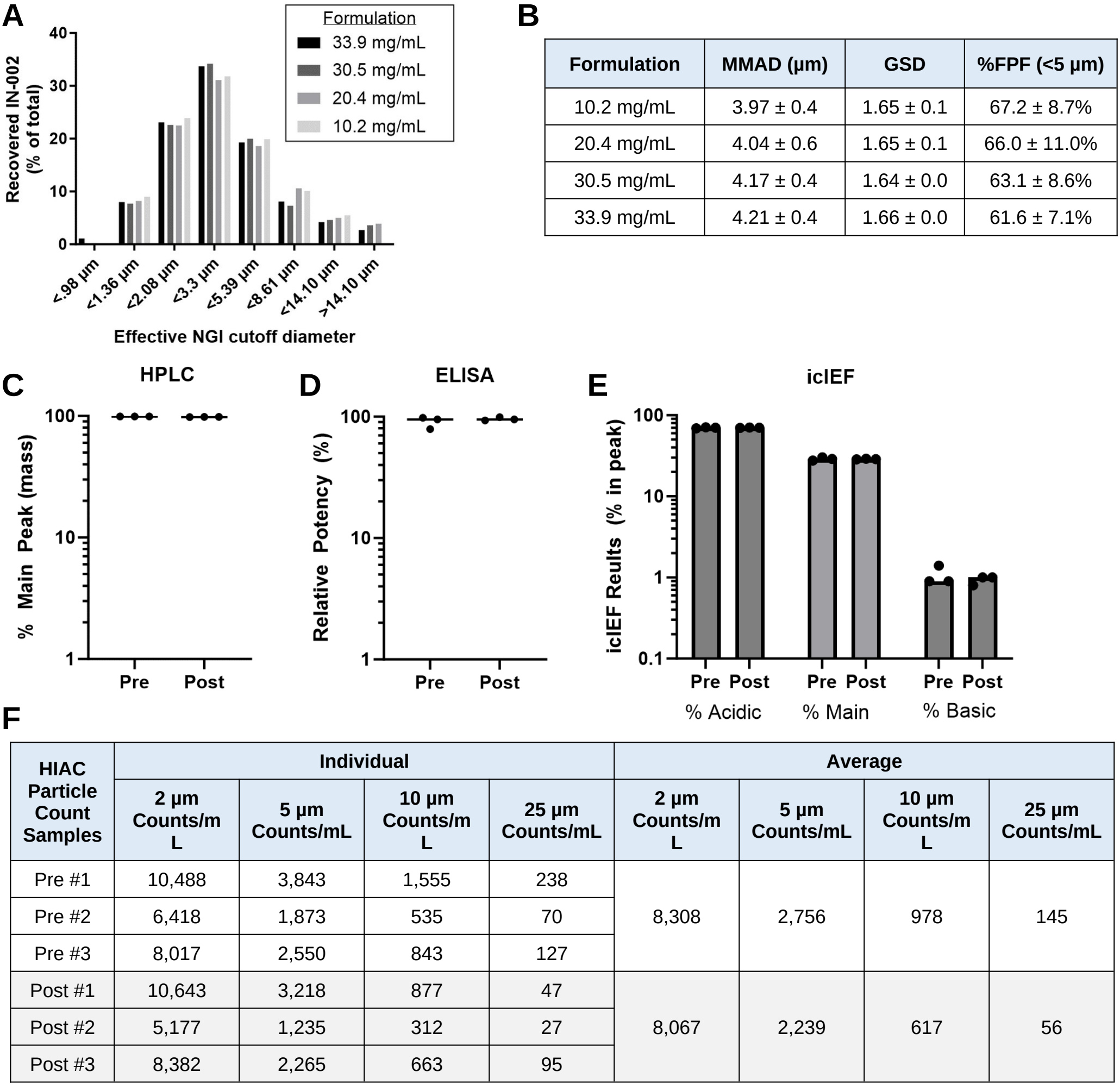
IN-002 retains full biophysical stability and activity after nebulization. IN-002 was nebulized via VMN and collected in a Copley Next-Gen Impactor (NGI) to determine aerosol particle size distribution (APSD). **(A)** Fraction of IN-002 found in different stages of the NGI following nebulization of different concentrations of IN-002, and **(B)** summary of the aerosol characterization at different IN-002 concentrations. Data represents n=3 independent nebulization experiments for each of 4 IN-002 concentrations tested. IN-002 nebulized at the highest concentration were collected and further evaluated for stability and activity: **(C)** SEC-HPLC for physical size, **(D)** ELISA for relative potency of binding RSV F protein, and (**E)** icIEF for charge peak distribution. **(F)** High Accuracy (HIAC) subvisible particle counts in pre- and post-nebulized IN-002.

Next, we assessed whether IN-002 could retain its molecular stability and activity after nebulization. We found no appreciable change in the binding affinity of IN-002 to the RSV-F protein (Figure 2D), and no differences in size and percent main peak representing intact IN-002 by SEC-HPLC (Figure 2C). We also found no changes in charge heterogeneity analysis via icIEF (Figure 2E), with comparable fractions of acidic, main, and basic peaks across the pre- and post-nebulized samples. These results confirmed that IN-002 fully maintains its biophysical stability, functional activity and molecular integrity following nebulization.

We further measured the subvisible particle content of IN-002 before and after nebulization using high-accuracy (HIAC) particle counting. Pre- and post-nebulized samples exhibited comparable particle counts across all measured size ranges (≥2 µm, ≥5 µm, ≥10 µm, and ≥25 µm), with average counts of 8,308 vs. 8,067 particles/mL at ≥2 µm and 145 vs. 56 particles/mL at ≥25 µm, respectively (Figure 2F). The absence of any meaningful increase in subvisible particulates following nebulization further confirms that the nebulization process does not induce aggregation or particulate generation.

### Nebulized IN-002 greatly improves virologic endpoints in RSV-infected neonatal lambs

We proceeded to evaluate the efficacy of nebulized IN-002 in a blinded study in the neonatal lamb model, which can be infected with human RSV and produce many of the clinical disease hallmarks associated with RSV infections in infants. We administered a high dose of the RSV Memphis M37 strain (6 mL at 1.1 x 10^7^ FFU/mL) to neonatal lambs that were 3–5 days old on Day 0 to establish consistent and extensive pulmonary infection in the inoculated animals. We then waited 3 full days before initiating treatment, a period during which RSV reaches peak viral titers in the lung (typically by Day 2; [23]). We randomized the animals to receive nebulized treatments of either saline (control) or IN-002 at two different dose levels (12.5 mg or 50 mg per day) on Days 3, 4, and 5, and sacrificed the animals on Day 6 post-infection for virologic and histopathologic assessments (**Figure 3A**). The team executing the lamb study was blinded to the treatment groups.

**Figure 3:**
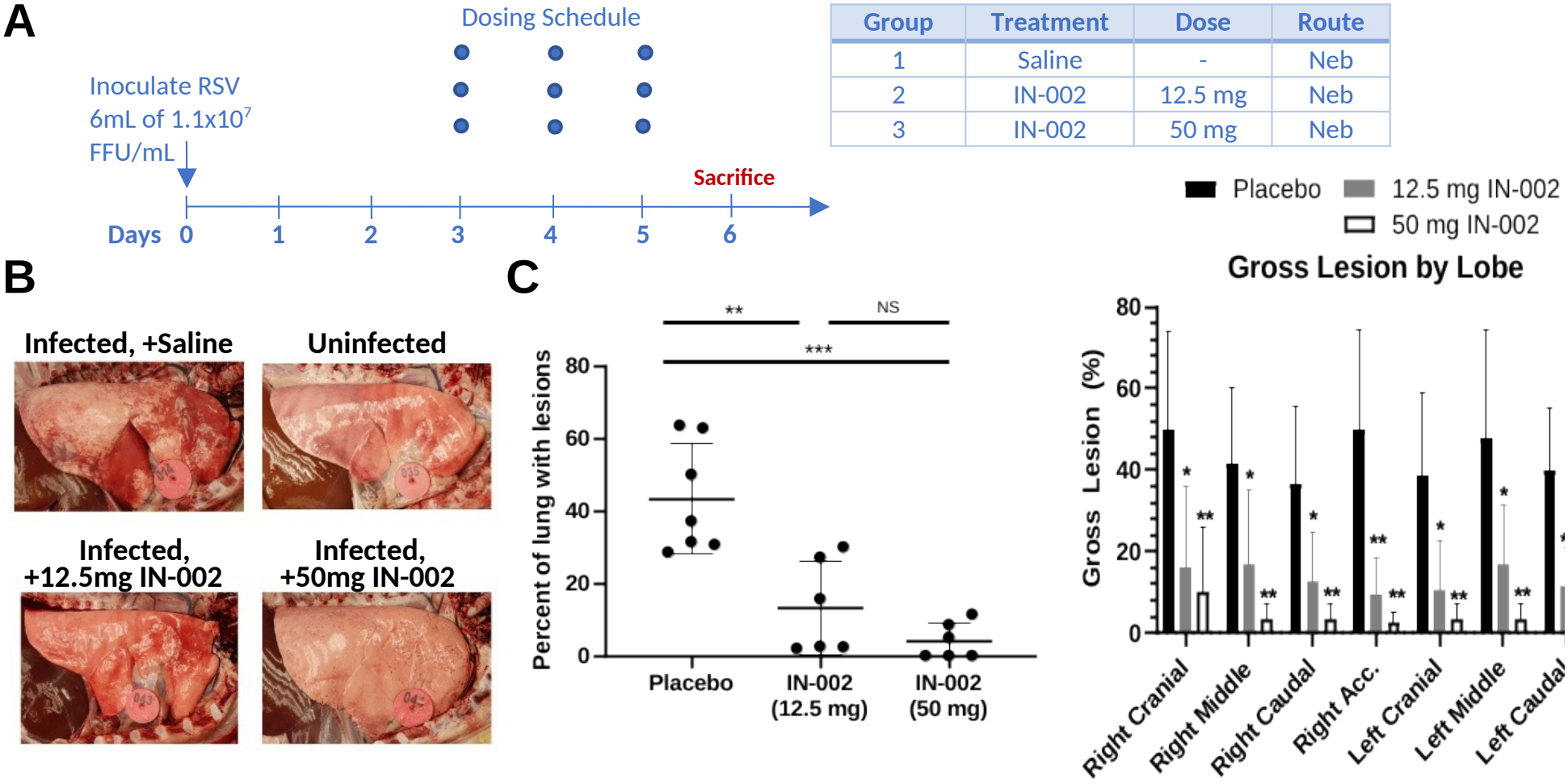
Delayed nebulized therapy with IN-002 rapidly resolves RSV disease in neonatal lambs infected with human RSV. **(A)** Study design: neonatal lambs (3-5 days old) were infected with RSV (Memphis M37 strain) on Day 0, and initiated treatment at 3 days post-infection. Animals received daily saline (control) or IN-002 (at 12.5mg or 50 mg per day) on Days 3, 4, and 5, followed by sacrifice on Day 6. **(B)** Gross images of lamb lungs at the time of sacrifice. **(C)** Blinded quantitative assessment of the gross lung lesion scores, based on the fraction of lung tissue involvement. **(D)** Percent of lung with gross lesions, separated by the lobes of lung (via Welch’s Test). In Student’s T test comparisons for percent of lung with gross lesions, *, **, and *** represent unadjusted p<.05, <.01, and <.001, respectively.

Immediately upon sacrifice, it was possible to ascertain both the impact of the RSV infection and the impact of nebulized IN-002 through gross inspection of the harvested lungs (Figure 3B) to assess lesion score, a metric that reflects the percent involvement of inflammation and damage. In infected animals receiving only saline treatment, we saw more than 40% RSV associated lesion. In contrast, nebulized IN-002, particularly at the high dose, led to reductions in gross lung lesions to levels approaching those for uninfected animals (**Figure 3C**). From blinded scoring, we found the percentage of lung tissue with gross lesions decreased from an average of 44% in controls to 13% and 4% in animals receiving 12.5 mg and 50 mg daily doses of IN-002, respectively (**Figure 3C**). Importantly, the marked improvement was consistently observed across every lobe of the lungs collected, indicating that the viral inoculation method was sufficient to cause extensive RSV infection throughout every part of the lungs, and that nebulized IN-002 achieved uniform delivery and effectively suppressed infection-induced inflammatory damage throughout the respiratory tract (**Figure 3D**).

The marked reduction in gross lesions came along with an impressive reduction of RSV viral titers in IN-002 treated animals: IN-002 reduced the RSV titers in lung tissues, measured via infectious focus-forming units per mL (FFU/mL) of lung homogenate, by at least two logs in both treatment groups (**Figure 4A**). We observed similarly large reductions in viral load in the bronchoalveolar lavage fluid (BALF), with viral load decreasing from an average of 217,761 FFU/mL in animals treated with saline control to an average of just 267 FFU/mL (817-fold reduction) and 41 FFU/mL (5,261-fold reduction) in the animals treated with 12.5 mg and 50 mg of IN-002, respectively (**Figure 4B**). We also measured the viral titers based on qPCR, which unlike the FFU assay described above, measures inactivated/non-infectious viral particles in addition to the infectious particles, and found the higher dose of IN-002 was able to reduce RNA copy number by ∼10-fold in lung tissues and >30-fold in BALF compared to saline (Figure 4C and 4D). RNAscope analysis supported these trends, with significantly lower RSV RNA levels in the bronchioles and a dose-dependent decrease in the alveoli of IN-002-treated animals (Figure 4E–G). Similar findings were identified on IHC analysis of viral antigen in the bronchioles and alveoli (**Figure 4H and 4I**). Altogether, these findings indicate that inhaled IN-002 was highly effective at suppressing RSV viral load within just days of initiating treatment, underscoring its potential to reduce the viral burden directly at the site of infection.

**Figure 4:**
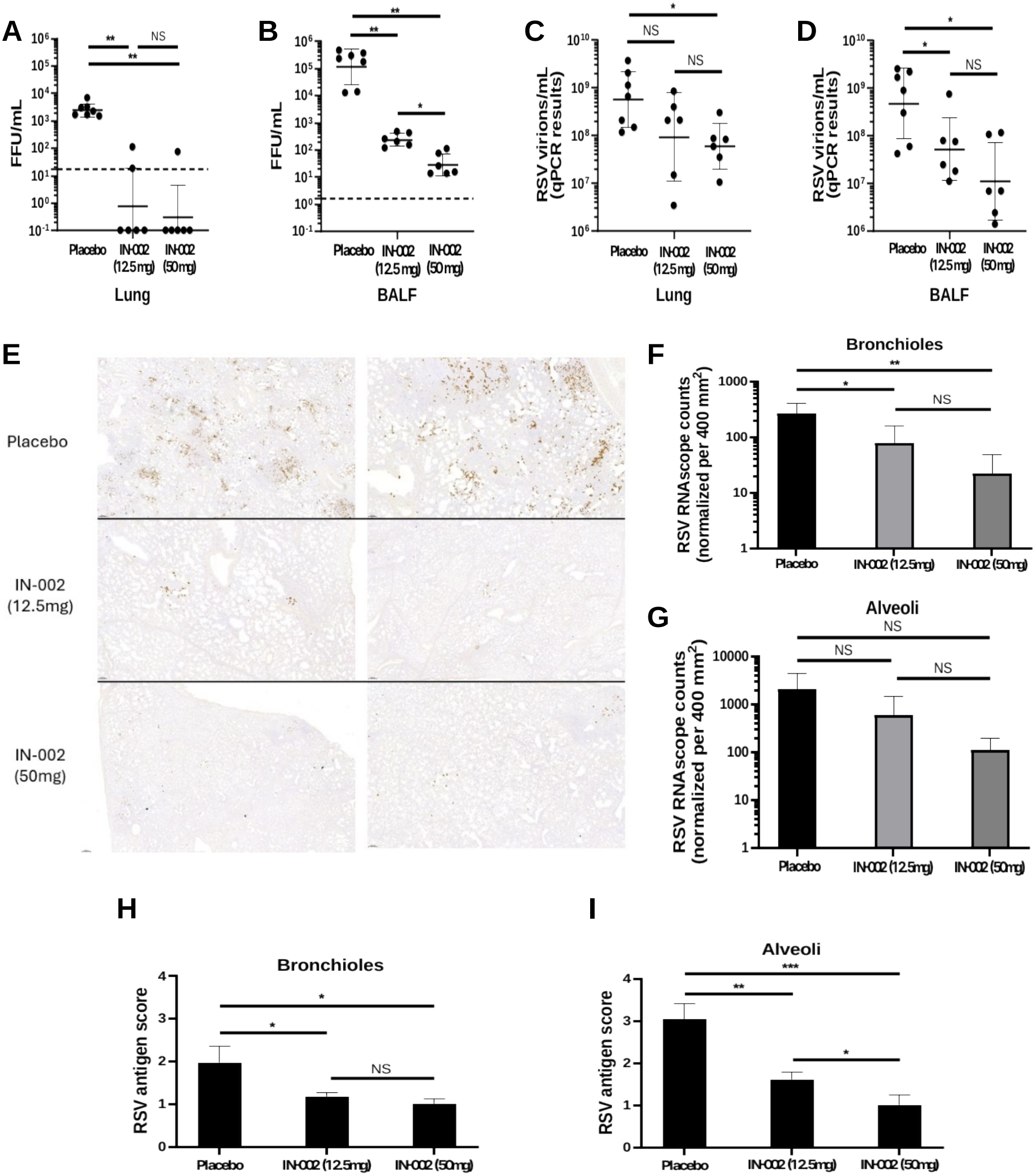
IN-002 significantly reduces RSV viral titers and viral antigens in the neonatal lamb respiratory tract. **(A, B)** Infectious titers based on fluorescent focus-forming units (FFU) in **(A)** lung homogenate and **(B)** BALF**. (C, D)** qPCR-based RSV viral titers in **(C)** lung tissue and **(D)** BALF**. (E)** Representative images of RSV RNA detected by RNAscope in lung sections from each treatment group. **(F, G)** Quantitative RNAscope findings in **(F)** bronchioles and **(G)** alveoli, normalized to lung tissue surface area. **(H, I)** RSV antigen score by immunohistochemistry in bronchioles **(H)** and alveoli **(I).** *, **, and *** represent p<0.05, <0.01, and <0.001, respectively, in an unadjusted one-tailed Student’s t test.

To characterize the pharmacokinetic profile of IN-002 in the airways, we measured mAb concentrations in bronchoalveolar lavage fluid (BALF) and tracheal wash collected at sacrifice. BALF concentrations were corrected for the dilution inherent to the lavage procedure using paired urea measurements in BALF and terminal plasma. In the main study animals that received 3 daily doses of 12.5 mg or 50 mg of IN-002 and were sacrificed 24 hours after the last treatment, IN-002 was readily detected in BALF, indicating sustained mAb presence throughout the airways. Animals that received 12.5 or 50 mg daily doses of IN-002 had median BALF concentrations of 9.1 µg/mL and 11.3 µg/mL, respectively, 1 day after the final dose (**Supplementary Figure 1A)**; these residual BALF concentrations exceeded the *in vitro* IC50 of IN-002 (29 ng/mL) by more than 80-fold in every animal with quantifiable IN-002, indicating that inhibitory concentrations of IN-002 were maintained in the airways throughout the treatment period. A separate cohort of PK animals received a single nebulized dose of 12.5 mg or 50 mg and was sacrificed 1 hour later. Each was lavaged up to four times, twice in each lung. A single nebulized dose deposited IN-002 throughout the lower airways at concentrations orders of magnitude above the neutralizing threshold: per-animal means ranged from 87 to 475 µg/mL at 12.5 mg and from 222 to 2,871 µg/mL at 50 mg (Supplementary Figure 1A), with the lowest individual animal average approaching 3,000-fold over the IN-002 IC50. With three animals per dose, and lavage recovery varying several-fold between samples, this cohort was designed to confirm airway deposition after a single dose rather than to establish dose proportionality. Tracheal wash concentrations in the same animals were higher still, with medians of approximately 3,022 µg/mL and 8,817 µg/mL at 12.5 mg and 50 mg, respectively (**Supplementary Figure 1B**), confirming that nebulized IN-002 achieves highly inhibitory concentrations in both the upper and lower respiratory tract shortly after dosing. The substantially higher concentrations measured at 1 hour compared to 24 hours post-dose are consistent with progressive mucociliary clearance and absorption of mAb from the airway surface over time, and even the trough concentrations at 24 hours remained well above the levels needed for effective viral neutralization.

### Nebulized IN-002 significantly improves histopathologic endpoints in neonatal lambs

We next performed histopathologic examination to assess the protective effects of IN-002 against RSV-induced lung pathology. Tissue scores were assessed by an analyst blinded to treatment allocation. Consistent with the marked reduction in viral titers in both the BALF and lung tissues, we found IN-002 significantly alleviated all of the key hallmarks of RSV-induced lung pathology. Cumulative histology scores, a composite metric reflecting the sum of all individual histopathologic assessments, were markedly elevated in saline-treated control animals relative to uninfected animals. Treatment with IN-002 resulted in a dose-dependent reduction in the cumulative score, with animals receiving 50 mg daily achieving scores that approached those of uninfected controls (**Figure 5A**). Specifically, we assessed bronchiolitis (**Figure 5B**), consolidation (**Figure 5C**), syncytial cell formation (**Figure 5D**), and neutrophil infiltration (**Figure 5E**). In each of these categories of histopathology assessment, higher scores in the control group indicated more severe disease, while both IN-002 treatment doses resulted in marked improvements. In all cases, IN-002 was able to achieve a statistically significant reduction compared to saline control. Together, these findings highlight the potential of inhaled IN-002 to significantly reduce both virologic and histopathologic evidence of disease in an RSV infection model.

**Figure 5:**
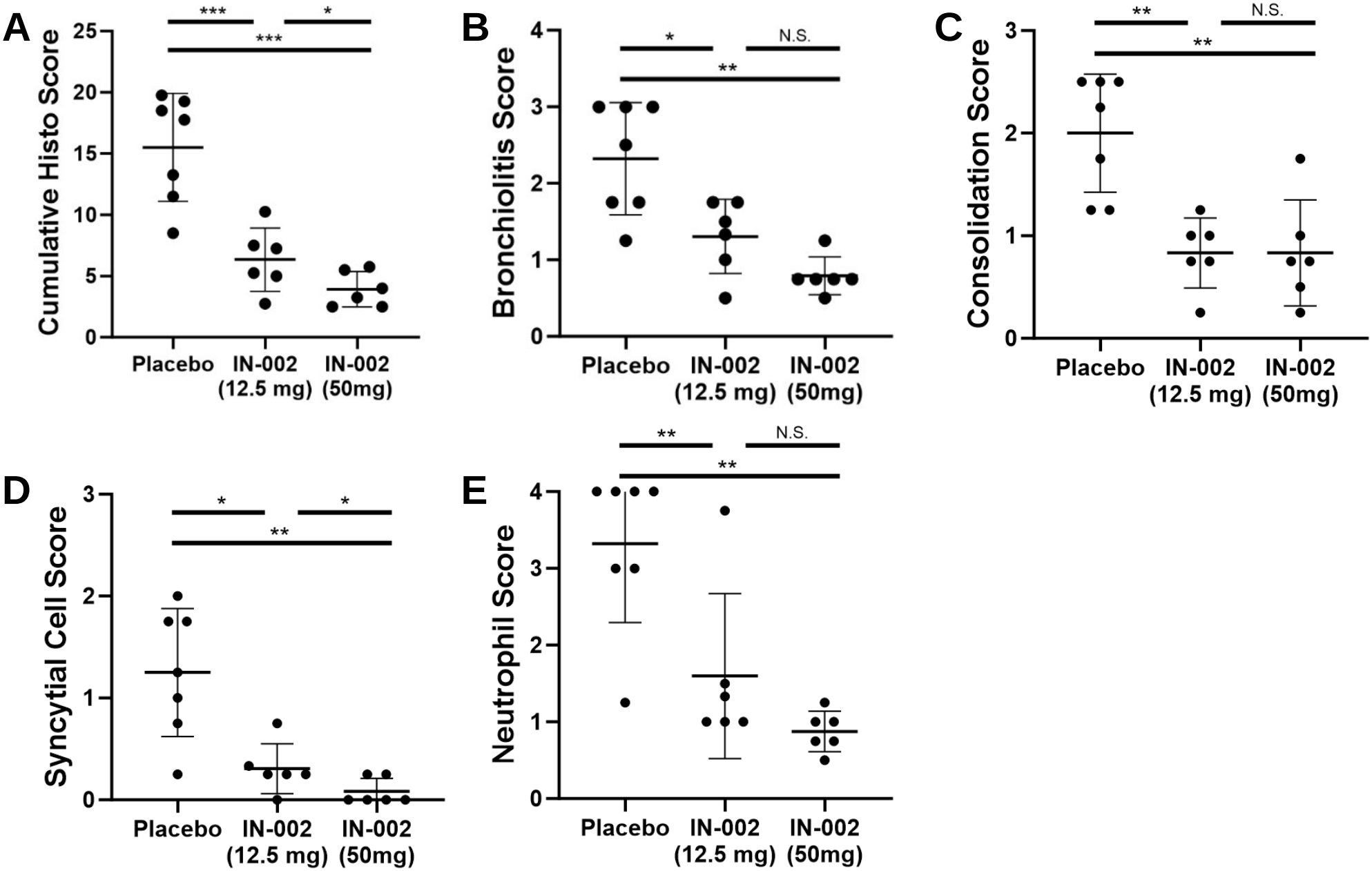
Nebulized IN-002 provides potent protection against histopathologic evidence of RSV disease. **(A)** Cumulative histology score, **(B)** Bronchiolitis score, **(C)** Consolidation Score, **(D)** Syncytial cell score, **(E)** Neutrophil infiltration of lung tissues. *, **, and *** represent p<0.05, 0.01, and 0.001, respectively on two-tailed Student’s T test, not adjusted for multiple comparisons. N.S. denotes no significant difference in score. Histopathological scoring systems were adapted from Larios Mora et al. [23], and are ordinal rather than linear: for bronchiolitis (panel B), for example, a score of 2 corresponds to epithelial degeneration involving less than 10% of the airway lumen, a score of 3 to involvement of 10–50% of the lumen with cell debris and neutrophils, and a score of 4 to circumferential bronchiolitis with dense adventitial lymphocytes, so a one-point increase near the top of the scale represents a far greater change in severity than one near the bottom. Group averages and statistical comparisons were calculated, and groups with higher scores across these metrics typically exhibited worse signs and symptoms of disease. Animal numbers per group varied across treatment conditions and analyses, but are represented as individual datapoints for each animal in each group for every analysis.

To assess the impact of IN-002 treatment on the inflammatory milieu in the lungs, we measured the expression of a panel of cytokines and chemokines in BALF collected at sacrifice by RT-PCR. Several pro-inflammatory mediators appeared elevated in saline-treated RSV-infected animals relative to uninfected controls, including CXCL10 (IP-10), CCL2 (MCP-1), CCL3 (MIP-1α) and IFN-λ, with partial recovery toward uninfected levels in IN-002-treated animals. However, the assay was run without a housekeeping gene for normalization, and standard curve amplification efficiencies fell outside the conventionally accepted 90-110% range for every cytokine target measured, ranging from 56.5% to 76.3% for eight of the nine targets and reaching 122.0% for IL-13. These data are therefore reported as descriptive only, and are presented in full in Supplementary Table 3.

### IN-002 was found to be safe in a GLP inhalational toxicology study in rats

Toxicology studies, performed to Good Laboratory Practice (GLP) standards, are a pre-requisite to advance novel therapeutics such as IN-002 into human studies. We conducted a GLP inhalation toxicology study in healthy Sprague Dawley rats. To support the tox study, we first completed a GLP tissue cross-reactivity study (TCR), designed to evaluate for any potential off-target binding specificity across a panel of tissues from both human and the preclinical toxicology species (in this case, rat) to ensure that the chosen species is suitably representative of any theoretical human binding. The TCR study showed that IN-002 displayed only limited cytoplasmic binding across both human and rat tissues, without membrane-bound interactions that are typically more reflective of potential systemic toxicity. The comparability of tissue binding in both human and rat panels of tissues confirmed that rats were a suitable toxicology species, and the absence of significant off-target binding in membrane-associated structures supports a likely favorable safety profile for IN-002.

We then proceeded with the formal inhalation toxicology study in healthy Sprague Dawley rats, including saline and buffer controls, nebulized IN-002 at low and high dose levels, and a comparator group receiving IN-002 intravenously (Figure 6A). The nebulized IN-002 was administered over a 14-day period to achieve at least 10x greater than the intended maximum human dose. Following the exposure phase, rats were monitored for an additional 14-day recovery period. No mortality or adverse clinical signs were observed across any treatment groups during the exposure or recovery periods. Daily animal observations did not reveal any test article-related findings. There were no test article-related effects on body weight (**Figure 6B, C**), food consumption, or respiratory parameters in rats exposed to IN-002. Respiratory function was assessed by head-out plethysmography coupled to a pneumotachograph in five main-study animals per sex per group at pre-test and post-dose on Days 1 and 14, and showed no statistically significant differences in tidal volume or in minute volume (the total volume of air moved through the lungs each minute, calculated as respiratory rate multiplied by tidal volume) between IN-002-exposed rats and vehicle control. Statistically significant increases in respiratory rate were recorded in high-dose males at pre-test and in high-dose females on Day 14; the former preceded the first dose of IN-002 and the latter reflected the unusually low variance of that group, and neither was considered test article-related. Achieved inhaled doses were 36.8 and 40.6 mg/kg/day in males and females at the low dose, and 73.8 and 80.1 mg/kg/day at the high dose. Detailed physical examinations, ophthalmic examinations, clinical pathology (clinical chemistry, hematology, coagulation and urinalysis) and functional observational battery assessments were also performed and revealed no test article-related findings, and no confirmed anti-drug antibody activity was detected.

**Figure 6.**
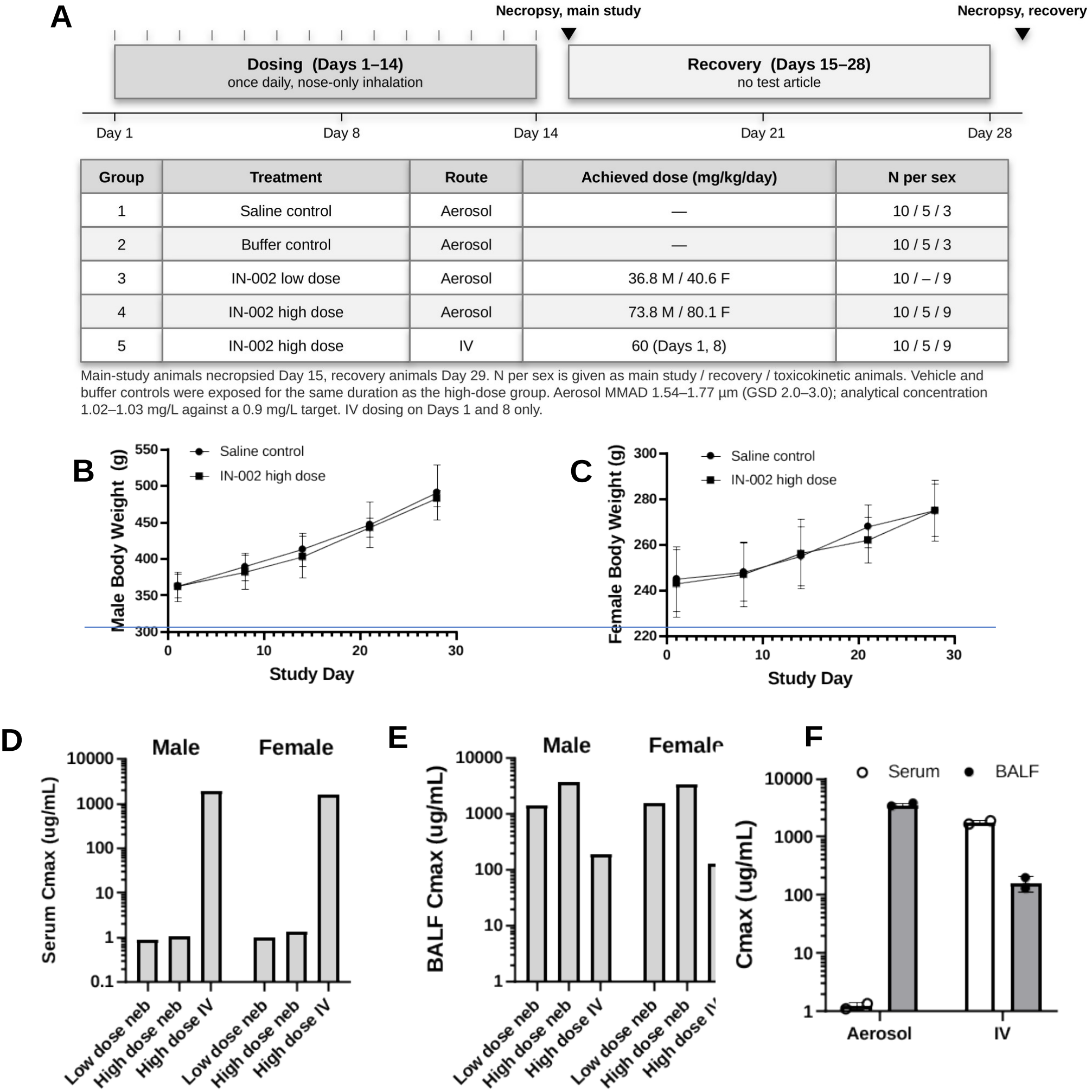
IN-002 was well tolerated in a 14-day GLP inhalation toxicology study in rats, and achieved high airway exposure with minimal systemic exposure. **(A)** Study design. Rats received saline control, buffer control or IN-002 once daily for 14 consecutive days by nose-only inhalation, or IN-002 by intravenous administration, followed by a 14-day recovery period. **(B, C)** Group mean body weight in **(B)** male and **(C)** female rats across the treatment (Days 1–14) and recovery (Days 15–28) phases, shown as mean ± SD; n = 15 per sex through Day 14 and n = 5 per sex thereafter, when only the recovery cohort remained. Body weight trajectories were indistinguishable between IN-002 and vehicle control throughout. (D) Serum Cmax and (E) BALF Cmax, by group and sex. **(F)** Serum and BALF Cmax at the high dose, comparing nebulized (aerosol) and intravenous (IV) dosing. Values for the aerosol groups were collected on Day 14 and values for the IV group were collected on Day 8. Saline controls were below the limit of quantitation and are not plotted. Individual points in D to F are the male and female values rather than replicate measurements.

Clinical pathology parameters, including hematology, clinical chemistry, and coagulation, indicated no changes greater than “minor, non-adverse” in electrolyte levels (sodium, potassium, chloride) or enzyme levels (AST, bilirubin, and alkaline phosphatase). Any observed changes were reversible and were not considered clinically significant. Analysis of serum and BALF levels of IN-002 confirmed high level of IN-002 in the lung, on the order of ∼3 mg/mL (**Figure 6E**), without significant systemic distribution of mAb. Rats that received inhaled treatment had very low serum Cmax, on the order of ∼1 µg/mL, in contrast to animals receiving IN-002 systemically (1,900 µg/mL in males and 1,660 µg/mL in females) (**Figure 6D, F**). The much higher local drug concentration in BALF compared to serum confirms the value of inhaled dosing for IN-002.

Finally, no adverse changes were observed in organ weights, and histopathologic evaluations revealed no IN-002-related macroscopic or microscopic abnormalities in any target tissues. In summary, the 14-day GLP inhalation toxicity study supported a favorable safety profile for IN-002, with a No Observed Adverse Effect Level (NOAEL) identified at the highest achieved inhaled doses of 73.8 mg/kg/day in males and 80.1 mg/kg/day in females.

## Discussion

Despite the recent availability of vaccines and immunoprophylaxis, RSV-associated morbidity and hospitalization in infants and vulnerable adults remains a major burden on the healthcare infrastructure [24, 25]. Indeed, among adults aged 75 and older, the testing-adjusted RSV hospitalization rate in 2024-25 was 426.9 per 100,000 (95% CI 366.6-510.8) [26], in the same range as the highest rates recorded in the seasons before RSV vaccines became available [27]. While hospitalization rates among infants <1 year old has decreased between 2022-23 and 2025-26, rates of RSV hospitalization among children aged 1-4 years has remained stubbornly high, reducing from 372 to 255 per 100,000 over the same time span [28]. Even for RSV-infected infants who escape hospitalization, 56% still had ongoing symptoms 14 days later, and 36% still had at least one symptom after 30 days, highlighting the protracted disease burden to both the child and the family [29]. These realities underscore the major unmet need for effective treatment options for symptomatic RSV-infected individuals of all ages. Here, we demonstrate that IN-002, a potent tetra-Fab neutralizing mAb designed for inhaled dosing, can effectively reduce not only the viral burden but more importantly mitigate RSV-induced inflammatory lung damage such as bronchiolitis and neutrophil infiltration within just 3 days of treatment, even when treatment was withheld and only initiated at peak viral titers. Together with supportive findings from GLP toxicology studies and our recent clinical experience with IN-006 that demonstrates the excellent safety and vastly superior pulmonary concentrations achieved with inhaled mAbs [30], our work strongly supports advancing IN-002 into clinical studies as a first-in-class inhaled treatment for RSV.

The neonatal lamb model offers unique advantages for studying RSV. Neonatal lambs not only possess pulmonary physiology similar to those in infants [31–34], but also recapitulate key RSV-associated pathologies observed in human infants [31, 34–36]. Unlike rodent models such as cotton rats, neonatal lambs allow us to evaluate the effectiveness of delayed treatment, when viral titers are already at peak levels in the lung [36], on a broad range of RSV-associated inflammatory pathologies that closely associate with the disease processes that can result in hospitalization in humans. The similar anatomical size of lamb lungs to human infants also allows us to directly evaluate inhaled delivery via nebulization using vibrating mesh nebulizers similar to those for human use. Notably, the efficacy of IN-002 observed here in the lamb studies compares favorably to other RSV treatments that have been tested in the same model. This includes JNJ-53718678 [32] and JNJ-49214698 [33]; the former advanced into Phase 2 clinical studies on the basis of neonatal lamb results, and exhibited promising efficacy in both adults and infants [32], with efficacy in adults comparing favorably to what was recently observed for zelicapavir (EDP-938). Indeed, IN-002 achieved not only a greater reduction of infectious viral titers in both the airways and lung tissues in the same lamb model, but also substantially lower gross lesion scores that are reflective of an overall lower inflammatory burden. This supports the notion that inhaled administration, by achieving highly inhibitory concentrations of neutralizing mAbs directly at the site of infection as soon as dosing is initiated, may be a superior approach to treating RSV.

A key challenge that has precluded the development of effective antivirals for RSV to date is safety, particularly in the vulnerable populations that are most at-risk with severe RSV infections. Indeed, there has been no shortage of investigational molecules that have advanced into clinical studies for RSV. However, within the past decade alone, the clinical development of numerous small molecule antivirals - AL-8176 (Lumicitabine, Alios/Janssen [37, 38]), JNJ-53718678 (rilematovir, Janssen [39]), RV521 (Reviral/Pfizer [40]), RV299 (Reviral/Pfizer [41]), BTA-C585 (Aviragen [42]) and more - has been halted, for reasons spanning both safety and insufficient efficacy. In contrast to these small molecules, we expect IN-002 to carry a substantially lower risk of such toxicities. Anti-RSV mAbs have already been used in millions of infants (Synagis®, Beyfortus®) with an outstanding track record of safety, and our recent clinical studies with a different inhaled antiviral mAb have validated inhaled dosing of mAbs to be very safe [30]. Consistent with the expected outstanding safety profile, our GLP TCR study showed no detectable membrane staining across an extensive panel of human and rat tissues, a finding that reduces concerns for off-target effects and potential toxicity. Our GLP inhalation tox studies in rats also detected no adverse clinical signs, body weight changes, or organ pathology at the highest inhaled dose that could be achieved in rodents, a dose threshold that far exceeds the human dose. The absence of adverse findings in organ weights and histopathology in target tissues further supports the expectation that IN-002 will be well tolerated in vulnerable populations.

Another commonly observed limitation with small molecule antivirals is viral escape [43, 44]. For example, in a human challenge study of the small-molecule fusion inhibitor presatovir, treatment-emergent substitutions in the RSV F protein that reduced susceptibility to the drug arose in 17% of treated participants and were associated with higher nasal viral load[45]. This is a key reason behind our interests in harnessing the motavizumab Fab to engineer IN-002. Unlike viruses such as influenza and SARS-CoV-2, RSV does not readily undergo antigenic drift, and the RSV-F protein has remained well conserved over the past 2 decades. Motavizumab targets the same antigenic site as palivizumab (i.e. Synagis®), but has a narrower escape profile: whereas several palivizumab-escape substitutions have been described, K272E is the principal motavizumab-escape variant reported to date. In sharp contrast to motavizumab, IN-002 only exhibited a ∼5-fold reduction in binding affinity against the K272E mutant. Coupled with the fact that K272E mutation confers strong survival disadvantage to the virion, and escape mutants against palivizumab has not been circulated in natural infection setting despite nearly two decades of palivizumab use [46], we expect IN-002 to be highly resistant to viral escape.

We believe achieving effective distribution of inhaled treatments to both the upper and lower respiratory tracts is critical for maximizing clinical efficacy. While infections are likely primarily initiated in the upper respiratory tract, by the time a patient is diagnosed with RSV, it is possible that RSV virions have already begun to spread into the lower respiratory tract. In rodents, the large volumes of fluids used to achieve intranasal dosing leads to substantial delivery to the lower respiratory tract, and thus does not reveal the challenge associated with limited pulmonary distribution following intranasal dosing in humans [47, 48]. A delivery method that reaches both the upper and lower respiratory tract should therefore maximize the time window available for treating an infection and prevent potential bronchiolitis and/or pneumonia. This led us to pursue nebulized delivery, which can generate aerosols enabling delivery to both the upper and lower respiratory tract, as we have shown in recent clinical studies [30]. Nebulized dosing also does not require coordinated breathing required for metered-dose inhalers or deep inhaled breaths commonly required for dry-powder inhalers, making it especially suitable for infants as well as older individuals with underlying pulmonary conditions.

A longstanding dogma in the field was that mAbs cannot be nebulized without substantial aggregation or loss of activity [22, 49], and cannot distribute uniformly throughout the lung, including the deep lung. As we have recently shown via *in vitro* studies [22, 36, 50], completed clinical studies [22, 30], mAbs entering clinical development [50] as well as here with IN-002, it is now possible to develop suitably formulated mAbs that fully retain activity and stability post-nebulization, particularly when delivered using handheld vibrating mesh nebulizers that reduce the shear stress and temperature gradients required to generate aerosols. Unlike systemic dosing regimens which place a substantial burden on the healthcare system for administration, the convenience of at-home treatment with direct inhaled dosing supports an early diagnosis-and-treat model where infected individuals are no longer brought into a healthcare facility in order to be diagnosed and treated. This in turn greatly reduces the burden on the healthcare infrastructure while reducing the risks of transmitting the infections to other patients or healthcare providers, as well as reduces the costs to diagnose and administer the treatment.

Altogether, our work here establishes IN-002 as a promising therapeutic candidate for RSV, offering convenient self-dosing and a highly favorable safety profile in preclinical models, as well as efficacy that compares favorably with other agents tested in the leading large animal model for RSV. These results, when combined with our other recent success in advancing mAbs for the treatment of human metapneumovirus [12] as well as ACE2-targeted viruses [50], further underscore inhaled delivery of antiviral mAbs as an emerging strategy for the management of diverse acute respiratory infections.

## Data availability

The data supporting the findings of this study are available within the paper and its Supplementary Information. Source data underlying the figures, and the full GLP toxicology and tissue cross-reactivity study reports, are available from the corresponding author on reasonable request.

## Materials & Methods

### Animal Study Ethical Approvals

All animal studies described in this work were conducted under the guidance of IACUC regulations and in line with pre-approved protocols to ensure minimal use of animals and to avoid discomfort. The neonatal lamb studies were carried out by LambCure and were performed in accordance with the animal welfare standards of the Legacy Research Institute which are in accordance with the Association for Assessment and Accreditation of Laboratory Animal Care (AAALAC) regulations (AAALAC #000992). The study also obtained approval from the Institutional Biosafety Committee (IBC) at the Legacy Research Institute under protocol (119-2018).

### Neonatal lamb model

PolyPay, Dorsett, or other cross lambs of both sexes in between 1 to 3 days of age (3-6 kg/animal) were obtained in the State of Oregon, USA. Two to 14 animals per pen were housed under controlled conditions that included a 12 h/day artificial light cycle (6 am – 6 pm). Animals were colostrum-deprived and fed, ad-libitum, colostrum-free lamb milk replacer from birth until sacrifice. Water was provided in the reconstituted milk. Lambs were given Naxcel (Ceftiofur sodium, Pfizer) subcutaneously once-daily to reduce/prevent secondary bacterial infections.

RSV-infected lambs were kept in a separate room from uninfected animals, with separate ventilation units as well as separate entrances and exits. In all contexts, control lambs were manipulated first, followed by RSV lambs, to avoid infection.

#### Production of challenge virus for neonatal lambs

RSV virus used in this study was Memphis 37 (M37) RSV, which is a wild type RSV-A [51] used previously in human clinical studies [52, 53]. RSV were propagated in HEp-2 cells and stored in −80°C in sucrose-stabilizing media.

#### Viral inoculation

Aerogen Solo nebulizers were used to administer virus (6 mL of RSV M37 strain at 1.1 x 10^7^ FFU/mL in media containing 20% sucrose) or control media (media from HEp-2 cells lacking RSV containing 20% sucrose) to each lamb.

#### Administration of mAb treatment

IN-002 was shipped at 4°C to the lamb study facilities. Target dose calculations assumed ∼11% effective inhaled dose [54], *i.e.,* for each 1 mL of liquid that was nebulized, 0.11 mL was assumed to be inhaled by the lambs, due to various inefficiencies such as accumulation of aerosol on the tubing between nebulizer and mask, the neonatal breathing pattern, as well as imperfect seals between the masks and lambs. mAbs and control solutions were administered using vibrating mesh nebulizers.

#### Sample collection from lambs

From neonatal lambs, blood was collected from the external jugular vein with a syringe and dispensed into K2EDTA tubes, then kept cold before centrifugation within 2 hours of collection (1,600g for 10 minutes at 4C). Plasma was stored at -80C until further analysis. The lungs were collected following sacrifice, photographed, and scored for gross lesion and samples were taken in 10% neutral buffered formalin for histopathological sectionss. BALF for qRT-PCR assessment of viral load was collected immediately by rinsing the right caudal lobe with 5 mL of cold double-modified Iscove’s media (DMIM) containing 42.5% Iscove’s modified Dulbecco’s medium, 7.5% glycerol, 1% heat-inactivated FBS, 49% DMEM, and 5 µg/mL kanamycin sulfate. The BALF was flushed through the major bronchus five times (with the single 5 mL aliquot) prior to final collection of about 2-6 mL of fluid. BALF for assessment of mAb and urea concentrations was collected from the right middle lung lobe using five 1mL flushes of 0.9% sterile normal saline, resulting in a total collection of about 2-3 mL BALF.

#### Infectious FFU Assay on BALF and lung tissue

Prior to use in the infectious focus assay, collected BALF samples were first centrifuged at 1,780 x g for 5 minutes to pellet any large debris, after which 800-850 µL of each clarified supernatant was removed and filtered at 0.45 µm using a Costar SPIN-X filter (Fisher Scientific, Hanover Park, IL, USA). At this point, the BALF samples were considered ready for infectious focus assay. Separately, 0.5 g of collected lung samples (pooled from 0.1 g from each of 5 lobes for each animal; right cranial, accessory, left cranial, left middle, and left caudal) were homogenized in 5 mL of DMIM on ice for 80 seconds using an OMNI TH homogenizer. One mL of each homogenate was again centrifuged at 1,780 x g for 5 minutes to pellet large debris. Before filtration at 0.45 µm. At this point, the lung sample homogenates were considered ready for infectious focus assay.

For the FFU infections assay, HEp-2 cells were grown to 70% confluence in 12-well culture plates in DMEM media supplemented to 10% heat-inactivated fetal bovine serum (FBS) and 50 µg/mL kanamycin sulfate. Each filter-clarified BALF sample was analyzed at full-strength and at four additional serial-dilutions of 1:10, 1:100, 1:1,000 and 1:10,000. Plates were incubated for 80 minutes in a CO2 incubator at 37°C and 5% CO2 with manual rocking every 20 minutes. 1 mL of culture medium was added to each well and cells were allowed to incubate for 48 hours after which medium was removed and cells were fixed with 60% acetone/40% methanol solution for 1 minute. The fixing solution was removed and plates were allowed to air-dry for 2 minutes after which each well was rehydrated with 1 mL TBS-0.05% Tween 20, pH 7.4-7.6 (TBST) for 1 minute with mild rotation. To block non-specific binding, 1 mL of 3% BSA (Fisher Scientific, Hanover Park, IL, USA) in TBST was added to all wells at room temperature with gentle rocking for 30 minutes. Primary polyclonal goat anti-RSV (all antigens) antibody (EMD Millipore, Billerica, MA) was diluted 1:800 in TBST containing 3% BSA; 325 µL of this was added to each well and plates were allowed to incubate overnight at 4°C with gentle rocking. The next day, plates were washed gently three times for 5 minutes each with TBST, then 325 μL secondary antibody [Alexa Fluor® 488 F (ab’) 2 fragment of rabbit anti-goat IgG (H+L), Molecular Probes/Life Technologies] diluted 1:800 in TBST containing 3% BSA was added to each well and allowed to incubate at room temperature for 30 minutes with gentle orbital rotation. Plates were rinsed two times for 5 minutes each with TBST and 1 mL of TBST was added back to each well prior to microscopic inspection. Plates were examined for the presence of fluorescing infectious foci using the FITC/GFP filter on an inverted stage fluorescence microscope (Olympus CKX41, Center Valley, PA, USA). Clusters of 5 or more fluorescing cells were counted as single infectious focal events.

#### Immunohistochemistry for RSV Antigen in Formalin-fixed Paraffin-embedded Lung Tissue Sections

Immunohistochemistry for visualization of RSV antigen was performed on 5 µm-thick formalin-fixed paraffin-embedded (FFPE) lamb lung tissue sections taken from the right and left cranial, left middle, and left caudal lung lobes of each animal in accordance with methods published previously [54]. Briefly, slides were heated for 15 minutes at 58°C, deparaffinized in xylene, rehydrated through a series of graded ethanol (100%, 95%, 70%) solutions including an intervening step (between the 95% and 70% ethanol steps) to block for endogenous tissue peroxidase activity with 3% H_2_O_2_ in methanol for 15 minutes, finally ending up in double-distilled H2O (ddH2O). Slides were then subjected to heated buffer antigen retrieval using TRIS-EDTA pH 9.0 containing 0.05% Tween 20 in a pressure-cooking device (Decloaking Chamber™ Plus, Biocare Medical, Concord, CA, USA) that heated the slides in retrieval buffer to 125°C within 18 minutes, then cooled them to 80°C within 22 minutes. Slides (still in retrieval buffer) were then cooled on ice for 20 minutes, rinsed with TBS-0.05% Tween 20, pH 7.4 (TBST) and incubated in TBST for 5 minutes. The upper and lower portions of each slide were then wax-penned (ImmEdge™ Pen, Vector Laboratories, Inc., Burlingame, CA, USA) to corral subsequent reagents. Using an OptiMax i6000 automatic staining machine (BioGenex, San Ramon, CA, USA) sections were blocked for 15 minutes with 3% bovine serum albumin (BSA) in TBST followed by blocking with 20% normal swine serum (NSS) (Life Technologies, Carlsbad, CA, USA) in TBST for another 15 minutes. Primary polyclonal goat anti-RSV (all antigens) antibody were applied for 90 minutes at room temperature diluted 1:500 in TBST containing 10% NSS and 3% BSA. After rinsing with TBST, biotinylated rabbit anti-goat secondary antibody (Kirkegaard-Perry Labs, Gaithersburg, MD, USA) diluted 1:300 in TBST containing 10% NSS and 3% BSA was applied for 45 minutes, after which slides were rinsed with TBST, treated with 3% H2O2 in TBST for 25 minutes, rinsed with TBST, and then incubated with streptavidin-conjugated HRP (Life technologies) diluted 1:200 in TBST for 30 minutes. After manual rinsing of the slides with TBST, color was manually developed in custom 12-slide plastic containers (Antibody Amplifier™ containers, ProHisto, LLC, Columbia, SC, USA) by applying Nova Red (Vector Laboratories, Inc.) for about 90 seconds followed by copious rinses with ddH2O, counterstaining with Harris’ hematoxylin (for 2 minutes), bluing with alkaline Scott’s water (for 1 minute), dehydration (back through graded ethanol solutions, ending with xylene), and cover slipping with Permount mounting medium (Sigma, St. Louis, MO, USA). Twenty unique 10× fields on each slide (containing two sections each) were assessed for RSV antigen staining by counting positively-stained cells within bronchioles and alveoli. The number of cells staining for RSV per field was then assigned a score according to the scale: 0 = no positive cells, 1 = 1-10 positive cells, 2 = 11-39 positive cells, 3 = 40-99 positive cells, 4 = >100 positive cells.

#### Urea measurement to estimate extent of lung fluid dilution

During collection of BALF, buffer was added to the lungs to rinse out lung fluid, which was subsequently used to estimate the concentration of mAb achieved in the airways. During this process, the lung fluid is inherently diluted by rinsing buffer. To correct for that dilution factor, the concentration of urea was measured in the BALF and in the terminal plasma; urea concentrations in lung fluid and plasma should be equivalent at steady state, and therefore dividing the plasma concentration of urea by the BALF concentration of urea provides an estimate of the extent of dilution of lung fluid. Urea concentrations were measured using a colorimetric assay kit per manufacturer’s instructions (Abcam ab83362).

#### Cytokine and chemokine gene expression by RT-PCR

BALF samples collected at the time of sacrifice were processed for RNA extraction and reverse transcription, and the expression of a panel of cytokine and chemokine transcripts was assessed by RT-PCR. The panel included CXCL10 (IP-10), CCL2 (MCP-1), CCL3 (MIP-1α), CD274 (PD-L1), IFN-β, and IFN-λ. No housekeeping or reference gene was included in the assay, and the reported values therefore reflect raw Ct-derived expression measurements without normalization to an endogenous reference transcript. Standard curve amplification efficiencies fell outside the 90–110% range conventionally expected for quantitative RT-PCR for all nine cytokine targets: CXCL10 76.3%, CCL2 71.8%, CCL3 67.8%, CD274 56.6%, CCL5 73.3%, IFN-λ 64.3%, IFN-γ 66.9%, IFN-β 56.5% and IL-13 122.0%. By comparison, the RSV M37 target assayed on the same plates had an efficiency of 91.7%. Accordingly, the cytokine expression data are presented as descriptive rather than quantitative, and absolute magnitudes of inter-group differences should be interpreted with this limitation in mind.

##### Gross lung lesion scoring

At necropsy, lungs were removed intact and photographed, and the percentage of tissue surface showing RSV-associated consolidation was estimated by a veterinary pathologist blinded to treatment assignment. Each of seven lobes was scored separately (right cranial, right middle, right caudal and accessory; left cranial, left middle and left caudal), and the animal-level gross lesion score was calculated as the arithmetic mean of the seven lobar scores.

#### Lung histopathology scoring

Formalin-fixed lung sections were stained with hematoxylin and eosin and scored by a veterinary pathologist blinded to treatment assignment, using the scoring system adapted from Larios Mora et al. [23]. Bronchiolitis, interstitial and alveolar inflammation with septal thickening and atelectasis, syncytial cell formation and neutrophil infiltration were each scored separately, and a cumulative histology score was calculated as the sum of the individual category scores. These ordinal scales are not linear measures of severity; an increase from a score of 1 to 2 does not correspond to the same increment in disease as an increase from 2 to 3.

#### RSV viral load by quantitative PCR

RSV genome copies in BALF and in lung homogenate were quantified by one-step reverse-transcription quantitative PCR, following the published lamb model protocol. For lung tissue, 0.3 g pieces from the right cranial, left cranial, left middle and left caudal lobes were homogenized in TRIzol (Invitrogen, Carlsbad, CA) and total RNA was isolated according to the manufacturer’s instructions, followed by DNase treatment (TURBO DNase, Ambion, Austin, TX) at 1:10 dilution in combination with RNaseOUT (Invitrogen). RNA purity and quantity were assessed by microvolume spectrophotometry, with A260/A280 greater than 1.95 for all samples, and RNA integrity numbers exceeded 8.0 by Agilent Bioanalyzer 2100. For BALF, 100 µL of lavage fluid was added to 1 mL of TRIzol at necropsy and extracted without DNase treatment; BALF RNA isolates were assayed at a 1:10 dilution against a standard curve generated from the BALF samples themselves in addition to a previously calibrated external standard curve. Reactions were carried out with One-Step Fast qRT-PCR Kit master mix (Quanta BioScience, Gaithersburg, MD) on a StepOnePlus instrument (Applied Biosystems, Carlsbad, CA) in conjunction with PREXCEL-Q assay-optimizing calculations. Primers and probe targeted the RSV M37 nucleoprotein gene (accession M74568): forward primer 5′-GCTCTTAGCAAAGTCAAGTTGAACGA, reverse primer 5′-TGCTCCGTTGGATGGTGTATT and hydrolysis probe 5′-6FAM-ACACTCAACAAAGATCAACTTCTGTCATCCAGC-TAMRA. Each reaction contained 0.784 ng total RNA per µL, determined to be optimal by PREXCEL-Q. Thermocycling conditions were 5 minutes at 50 °C, 30 seconds at 95 °C, then 45 cycles of 3 seconds at 95 °C and 30 seconds at 60 °C. Samples and standards were assessed in duplicate, and each quantification cycle (Cq) was converted to a relative initial quantity (X0) using X0 = EAMP(b − Cq), where EAMP and b are the exponential amplification efficiency and y-intercept of a sample-mixture-derived standard curve for RSV M37 nucleoprotein mRNA. The efficiency-corrected ΔCq method was used for quantification, and results were normalized to the total tissue RNA loaded per reaction, which was identical across all reactions. No-reverse-transcription control reactions were negative for RSV M37, and freedom from inhibition was confirmed by dilution-threshold analysis according to the PREXCEL-Q method. The standard curve for the RSV M37 target had an amplification efficiency of 91.7%. The limit of detection was 104 virions per mg of lung tissue, equivalent to 1.01 FFU per mg, and the limit of quantitation was 1,359 virions per mg of lung tissue.

#### RNAscope in situ hybridization

RSV RNA was localized in formalin-fixed, paraffin-embedded lung sections by RNAscope in situ hybridization using a probe directed against the hRSV M37 nucleoprotein gene (Probe-V-RSV-NP, Advanced Cell Diagnostics, catalogue number 439866), designed to target bases 8–1111 of the nucleoprotein coding sequence of accession KM360090.1. The assay was performed according to the manufacturer’s instructions for the RNAscope 2.0 HD Detection Kit (BROWN), user manual document 320497. Sections were examined by light microscopy and the number of bronchioles and alveoli containing positive signal was counted across the entire section rather than in selected fields. Counts were quantified separately within bronchioles and within alveoli for each animal and normalized to the lung tissue surface area assessed.

#### Quantitation of IN-002 in BALF and tracheal wash

Concentrations of IN-002 in BALF, tracheal wash and plasma were determined by enzyme-linked immunosorbent assay. BALF and tracheal wash concentrations were corrected for the dilution inherent to the lavage procedure using paired urea measurements as described above. Samples returning values below the limit of quantitation were reported as such and were not imputed. No lavages were excluded on the basis of recovery; across the 23 PK-cohort lavages assayed, the urea-derived dilution factor ranged from 19.4 to 715.9. Main-study animals were lavaged once. Animals in the PK cohort were lavaged four times, twice in the left lung and twice in the right, and each lavage was assayed separately; values from these animals are plotted in Supplementary Figure 1A as the mean of that animal’s lavages. Tracheal wash was collected once per animal and only from the PK cohort.

#### Statistical Analysis (lamb efficacy studies)

Data were generally not transformed, normalized, or evaluated for outliers prior to analysis. Unless otherwise indicated in the figure legend, data are presented as arithmetic mean ± SD in graphical formats, and the sample sizes for respective comparisons are noted in the figure legends. Unless otherwise indicated, statistical comparisons consisted of 2-sided Student’s t-test, assuming unequal variance (heteroscedastic). For all comparisons, the alpha was set as 0.05, and p values less than 0.05 were considered to represent significant differences. Calculations were not adjusted for multiple comparisons in the context of multiple treatment groups. Microsoft Excel was used for statistical analysis. Comparisons shown in Figure 4 used a one-tailed t-test, reflecting the a priori expectation that IN-002 treatment would reduce viral burden; all other comparisons were two-sided.

### Aerodynamic Particle Size Distribution Characterization

Generally, USP <1601> was adhered to for generation of data and calculation of mass median aerodynamic diameter (MMAD) and geometric standard deviation (GSD) after nebulization of mAb. Briefly, the Next Generation Impactor (NGI; MSP Corp, MN, USA) and collection stages were precooled to 4 °C for at least 90 minutes prior to experiments. A modified Yirdoc NEB-001 (NEB-108) handheld vibrating mesh nebulizer was loaded with enough mAb solution to ensure replicates could be performed while avoiding sputtering (i.e., remaining above the manufacturer’s minimum recommended volume). A custom mouthpiece, molded to the nebulizer/NGI inlet interface, was used to affix the nebulizer to the inlet with a tight seal. A solenoid in line with the NGI and vacuum (set to 15 L/min) was used to collect sufficient nebulized mAb at a given concentration. The nebulizer was actuated, and the solenoid was switched on to begin collection. Following nebulization, the vacuum and nebulizer were switched off and the NGI stages and inlet were removed. Quickly, the next set of stages and inlet were swapped in to perform a second replicate nebulization. Stages were washed with 5 mL of buffer and assayed by UV-visible spectroscopy at A280 for mAb mass deposition, which was used for calculation of MMAD, GSD, and FPF.

### GLP Rat Inhalational Toxicology

A 14-day repeated-dose inhalation toxicity study of IN-002 was conducted in compliance with Good Laboratory Practice (GLP) guidelines to evaluate the safety profile of IN-002 following aerosolized administration in rats. The study was conducted at IIT Research Institute (IITRI) under controlled conditions, using male and female Sprague-Dawley rats as test subjects.

#### Animals and Housing

Sprague-Dawley rats of both sexes, aged approximately 8–9 weeks at the initiation of dosing, were obtained from Charles River Laboratories. Animals were acclimated for at least 7 days prior to study start and housed individually in stainless steel cages in rooms with controlled temperature, humidity, and a 12-hour light/dark cycle. Food and water were provided ad libitum, with certified rodent diet and filtered tap water meeting or exceeding national standards.

#### Study Design and Dosing

The study included five groups: a vehicle control (nebulized saline), a buffer control, and three IN-002 treatment groups (low dose, high dose, and high-dose intravenous). The low and high-dose inhalation groups were exposed for different durations to achieve mean analytical aerosol concentrations of 1.02 ± 0.14 mg/L and 1.03 ± 0.09 mg/L, respectively, against a target concentration of 0.9 mg/L, while the intravenous group received 60 mg/kg on Days 1 and 8. Aerosol exposures were conducted once daily over 14 consecutive days, for 47 to 60 minutes in the low-dose group and 94 to 120 minutes in the high-dose group, followed by a 14-day recovery period for select animals.

#### Aerosol Generation and Exposure

IN-002 was aerosolized using a nose-only exposure system, which allowed for precise control of inhaled dose and limited systemic absorption via ingestion. Aerosol concentrations were continuously monitored in real-time using gravimetric and photometric methods. APSD was measured by cascade impaction. The MMAD was 1.77 ± 0.33 µm in the low-dose group and 1.54 ± 0.01 µm in the high-dose group (GSD 2.0–3.0), within the 1–3 µm target range and suitable for deep lung deposition.

#### Clinical Observations and Mortality

Animals were observed twice daily for mortality and clinical signs, with detailed clinical observations recorded before, during, and after each exposure session. Body weights were measured on study Days 1, 8 and 14, and on Days 21 and 28 during the recovery period. Food consumption was recorded weekly.

#### Respiratory Function Assessments

To evaluate potential respiratory toxicity, respiratory rate and tidal volume were measured, and minute volume (the total volume of air moved through the lungs each minute) calculated as the product of the two, using head-out plethysmography with a pneumotachograph at pre-test and on Days 1 and 14 in five main-study animals per sex in Groups 1-4. These measurements aimed to detect any test article-related changes in pulmonary function throughout the exposure period.

#### Clinical Pathology

On Day 15 (following the final exposure) and at the end of the recovery period, blood samples were collected for hematology, clinical chemistry, and coagulation analysis. Hematology parameters included red and white blood cell counts, hemoglobin, hematocrit, and platelet counts. Clinical chemistry assessments included liver and kidney function tests, electrolyte levels, and total protein. Coagulation parameters, such as prothrombin time, were also evaluated to assess any potential systemic effects of IN-002.

#### Toxicokinetics

Serum and bronchoalveolar lavage fluid (BALF) samples were collected from representative animals immediately following the last exposure to assess the toxicokinetic profile of IN-002. Concentrations of IN-002 were quantified in both serum and BALF using validated ELISA techniques, providing an assessment of dose proportionality and systemic versus localized lung exposure.

#### Necropsy and Organ Weights

Necropsy was performed on all animals at study termination and after the recovery period. Major organs, including the heart, liver, kidneys, lungs, and spleen, were excised, weighed, and evaluated for gross pathology. Relative organ weights were calculated to assess any treatment-related effects on organ size or weight.

#### Histopathology

Following necropsy, tissues from respiratory and non-respiratory organs were collected and fixed in 10% neutral-buffered formalin for histopathologic examination. Histologic evaluations were performed on lung tissues, as well as other target organs, with slides stained with hematoxylin and eosin (H&E). Lung sections were evaluated for signs of inflammation, necrosis, or other test article-related changes.

#### Statistical Analysis (GLP toxicology study)

All quantitative data, including body weight, food consumption, clinical pathology, organ weights, and respiratory function assessments, were analyzed using standard statistical methods. Differences between treated and control groups were considered statistically significant at p < 0.05.

### GLP Tissue Cross-Reactivity (TCR) Study

TCR study for IN-002 was conducted following GLP guidelines at Charles River Laboratories. The study was designed to evaluate the binding specificity of IN-002 in normal human and Sprague Dawley rat tissues, providing critical insights into potential off-target effects. IN-002, an anti-RSV F protein monoclonal antibody, was labeled with a detection reagent to assess its binding profile across a comprehensive panel of tissues from both species.

For human tissues, a diverse array of 38 formalin-fixed, paraffin-embedded (FFPE) samples representing various organ systems was selected. Similarly, 33 FFPE tissue samples from Sprague Dawley rats were used, reflecting major organs and tissues to ensure comprehensive evaluation. Sections of approximately 4–5 µm thickness were prepared and mounted on glass slides for analysis.

The slides were deparaffinized, rehydrated, and treated with antigen retrieval solutions to expose target epitopes for IN-002 binding. Following antigen retrieval, slides were blocked to prevent non-specific binding and then incubated with IN-002, followed by a labeled secondary antibody conjugated to a detection enzyme. Visualization was achieved using a chromogenic substrate, with bound IN-002 detected as localized color development. Negative control slides, incubated without IN-002, were included for each tissue type to assess background staining.

Staining intensity and localization (membrane, cytoplasm, or extracellular) were evaluated under light microscopy by a board-certified pathologist. Results were categorized based on intensity (none, weak, moderate, or strong) and distribution within each tissue sample. The absence of membrane staining in all samples was noted, and cytoplasmic and extracellular binding were limited to specific cell types, supporting a low likelihood of off-target toxicity in clinical applications. These findings establish the specificity of IN-002’s binding profile, with no concerning cross-reactivity across the evaluated tissues.

### IN-002 drug substance and drug product

IN-002 was produced using stably transfected Chinese Hamster Ovary (CHO) cells.

#### Analytical characterization of IN-002

Identity, purity, potency and general attributes of IN-002 were assessed using the panel of release assays established for the GMP drug product. Protein concentration was determined by variable path-length ultraviolet absorbance at 280 nm (SoloVPE). Size heterogeneity and aggregation were assessed by size-exclusion high-performance liquid chromatography (SEC-HPLC), with main peak and high-molecular-weight species (HMWS) reported as percent area. Covalent integrity and chain stoichiometry were assessed by capillary electrophoresis sodium dodecyl sulfate (CE-SDS) under reducing and non-reducing conditions. Charge heterogeneity and identity were assessed by imaged capillary isoelectric focusing (icIEF), with the pI of the main peak reported. Osmolality was determined by freezing-point depression (USP <785>) and pH by USP <791>. Sub-visible particulates were enumerated by light obscuration (HIAC) and reported per container at the ≥10 µm and ≥25 µm thresholds, against limits of not more than 6000 and 600 particles per container respectively, consistent with USP <787>/<788>.

Extended characterization comprised intact and reduced mass analysis by liquid chromatography-mass spectrometry, peptide-level profiling of post-translational modifications, and determination of secondary structure content by circular dichroism spectroscopy. Intact mass was used to confirm the predicted composition of four light chains and two heavy chains together with the expected N-linked glycosylation, and reduced mass analysis to confirm the individual chain masses and the predicted disulfide linkages.

RSV F protein binding ELISA: Binding of IN-002 to RSV F protein was measured by enzyme-linked immunosorbent assay and expressed as the half-maximal effective concentration (EC50). A monomeric form of the F protein derived from RSV A2 (UniProt P03420.1, Met1-Thr529) was used as the coating antigen. 96-well half-area plates (Costar 3690, Fisher Scientific) were coated with 0.5 µg/mL F protein and incubated overnight at 4 °C. Plates were blocked for 1 h at room temperature with 1% bovine serum albumin (TEKNOVA D5120). Samples were serially diluted in TEKNOVA diluent to generate standard curves spanning 1000 ng/mL to 0.2 ng/mL, added to the blocked plates and incubated for 1 h at room temperature. Plates were washed four times with phosphate-buffered saline containing 0.05% Tween 20, incubated for 1 h at room temperature with peroxidase-conjugated goat anti-human IgG Fc antibody (Rockland 709-1317) diluted in TEKNOVA diluent, and washed a further three times. Plates were developed with TMB substrate (ThermoFisher 34029) and the reaction stopped with 1N HCl (Sigma-Aldrich 320331). Absorbance was read at 450 nm with 650 nm reference on a microplate photodetector (accuSkan FC, Fisher Scientific). EC50 values were derived by four-parameter logistic regression as parameter C.

#### Live virus neutralization assay

Neutralization potency was determined against recombinant green fluorescent protein-expressing RSV (rgRSV, A2 strain) engineered to express luciferase in infected cells. Serial dilutions of IN-002 spanning 5000 ng/mL to 0.02 ng/mL were incubated with virions for 30 min, and the virus/antibody complexes were then adsorbed onto LLC-MK2 macaque kidney epithelial cells for 1 h at a multiplicity of infection of 0.4. Unbound complexes were washed away and cells were incubated for a further 72 h, after which cells were lysed and luciferin reagent added. Luminescence, which is proportional to the extent of RSV infection, was measured and half-maximal inhibitory concentrations (IC50) were derived by four-parameter nonlinear regression with variable slope.

#### Surface plasmon resonance

Association and dissociation rate constants for IN-002 and motavizumab binding to RSV F protein were measured by surface plasmon resonance. RSV F protein was captured on the sensor surface and antibody was flowed over as analyte; this orientation was selected after a reciprocal configuration, in which antibody was immobilized and F protein used as analyte, yielded substantially weaker apparent affinities consistent with steric constraint of the multivalent tetraFab in that format. Measurements were made at two F protein capture densities, corresponding to nominal F protein to antibody ratios of 1:1 and 20:1, to assess the contribution of avidity to the observed affinity. Rate constants (ka, kd) were fitted and the equilibrium dissociation constant calculated as KD = kd/ka.

#### Well-differentiated human airway epithelial cultures

RSV expressing a fluorescent reporter was pre-incubated at 10^4 TCID50/mL with either IN-002 or the comparator mAb 364 at 10 ug/mL for 1 h at 37 °C. 200 uL of each virus/antibody mixture was then inoculated onto the apical surface of the cultures for 2 h, after which the inoculum was removed. Three days later, reporter expression was assessed by fluorescence microscopy. A single antibody concentration was tested; because these cultures require 6-8 weeks to generate, the experiment was designed as a qualitative readout rather than a dose-response. The images shown were acquired from cultures infected with RSV expressing red fluorescent protein and have been pseudocolored green. Primary human tracheobronchial airway epithelial cells were obtained from the Marsico Lung Institute Tissue Procurement and Cell Culture Core at the University of North Carolina at Chapel Hill and cultured as described previously [12]. Cells were seeded onto collagen-coated semipermeable Transwell inserts (12 mm diameter, 0.4 µm pore size) and expanded in PneumaCult ALI-based medium. At confluence the apical medium was removed and cultures were maintained at an air-liquid interface for 4 to 6 weeks. Cultures were considered well differentiated once multiciliated cells were present and transepithelial electrical resistance reached at least 300 Ω·cm2. RSV expressing a fluorescent reporter was pre-incubated at 10^4 TCID50/mL with either IN-002 or the anti-human metapneumovirus mAb 364, each at 10 µg/mL, for 1 h at 37 °C. 200 µL of each virus/antibody mixture was then applied to the apical surface for 2 h, after which the inoculum was removed. Reporter expression was assessed by fluorescence microscopy 3 days later. A single antibody concentration was used, and the experiment was designed as a qualitative comparison rather than a concentration-response. Images were acquired from cultures infected with RSV expressing red fluorescent protein and are presented pseudocolored green.

#### Storage stability

A 12-month stability study was conducted on IN-002 drug product lot INH-23-0066 (Bionova lot 230125; formulated at 32.8 mg/mL) under 2-8 °C, 25 °C and 40 °C conditions, assessed by appearance, SEC-HPLC, binding ELISA and visible and sub-visible particulate counts. 40 °C was included as a thermal stress condition rather than a proposed storage condition. Results are reported in Supplementary Table 1, and freeze/thaw stability of bulk drug substance lot 1002551 in Supplementary Table 2.

## Author contributions

M.D.M., S.A., T.M. and S.K.L. conceived the study. M.D.M., S.A., R.P. and S.K.L. designed the experiments. S.A., L.B., K.B., E.F. and M.C. performed the experiments. M.D.M., S.A., L.B., K.B., E.F., B.F. and L.S. analyzed the data. M.D.M. and S.K.L. wrote the manuscript. B.F., R.P., T.M., and S.K.L. supervised the work. All authors reviewed and approved the final manuscript.

