## Supplementary Information (Supplementary Tables 1-3 and Supplementary Figure 1) for "Preclinical development of IN-002, a shelf-stable, inhaled biologic effective against RSV infections even at peak viral titer"

**Supplementary Table 1. Stability of IN-002.** Twelve-month stability of IN-002 under 2–8 °C, 25 °C and 40 °C storage conditions. 40 °C represents a thermal stress condition rather than a proposed storage condition. HMWS, high molecular weight species; LMWS, low molecular weight species; ND, not detected; NA, not applicable; SVP, sub-visible particles.

| Attribute | Condition | T = 0 | 1 mo | 2 mo | 3 mo | 12 mo |
| --- | --- | --- | --- | --- | --- | --- |
| SEC-HPLC main peak (% area) | 5 °C | 100 | 99.5 | 99.4 | 99.5 | 97.2 |
| | 25 °C | | 99.3 | 98.6 | 98.3 | 97.8 |
| | 40 °C | | 97.0 | 95.4 | 93.6 | 94.1 |
| Potency, EC50 (ng/mL) | 5 °C | 20.7 | 16.7 | 20.5 | 15.9 | 19.8 |
| | 25 °C | | 16.7 | 20.4 | 15.9 | 18.9 |
| | 40 °C | | 17.3 | 21.6 | 18.7 | 19.7 |
| Potency (% of standard) | 5 °C | NA | 96.4 | 96.3 | 104.3 | 98.3 |
| | 25 °C | | 96.4 | 95.8 | 104.3 | 93.8 |
| | 40 °C | | 99.8 | 101.5 | 122.6 | 97.8 |
| Sub-visible particles ≥ 10 µm (per mL) | 5 °C | 4 | 20 | 3 | 18 | 17 |
| | 25 °C | | 15 | 16 | 11 | 3 |
| | 40 °C | | 19 | 4 | 16 | 23 |
| Sub-visible particles ≥ 25 µm (per mL) | 5 °C | 0 | 1 | 6 | 0 | 0 |
| | 25 °C | | 3 | 4 | 0 | 0 |
| | 40 °C | | 3 | 0 | 0 | 0 |

**Supplementary Table 2. Freeze/thaw stability of IN-002.** Freeze/thaw stability of IN-002 over one, three and five freeze/thaw cycles, each cycle comprising overnight storage at −80 °C followed by thawing at 5 °C; values are the mean of two replicates. HMWS, high molecular weight species; LMWS, low molecular weight species; ND, not detected; NA, not applicable; SVP, sub-visible particles.

| Attribute | 1 cycle | 3 cycles | 5 cycles |
| --- | --- | --- | --- |
| SEC-HPLC main peak (% area) | 99.3 | 99.3 | 99.3 |
| SEC-HPLC HMWS (% area) | 0.7 | 0.7 | 0.7 |
| SEC-HPLC LMWS (% area) | ND | ND | ND |
| Potency, EC50 (ng/mL) | 20.1 | 19.0 | 18.9 |
| Potency (% of standard) | 92.7 | 87.9 | 87.3 |
| Sub-visible particles ≥ 10 µm (per mL) | 11 | 97 | 53 |
| Sub-visible particles ≥ 25 µm (per mL) | 2 | 5 | 0 |

### Supplementary Table 3. Cytokine Measurements at Sacrifice

| Target | Placebo mean ±SD | 12.5 mg IN-002 mean ± SD | 50 mg IN-002 mean ± SD | Uninfected Ctrl mean ± SD | % Recovery (12.5 mg)* | % Recovery (50 mg)* |
|---|---|---|---|---|---|---|
| **CXCL10 (IP-10)** | 0.32±0.33 | 0.24±0.28 | 0.19±0.13 | 0.019±0.02 | 27% | 43% |
| **CCL2 (MCP-1)** | 0.46±0.45 | 0.21±0.29 | 0.27±0.20 | 0.15±0.16 | 81% | 61% |
| **CCL3 (MIP-1α)** | 0.36±0.24 | 0.28±0.21 | 0.30±0.08 | 0.23±0.14 | 62% | 46% |
| **CD274 (PD-L1)** | 0.45±0.35 | 0.27±0.21 | 0.26±0.14 | 0.17±0.14 | 64% | 68% |
| **CCL5 (RANTES)** | 0.33±0.28 | 0.29±0.31 | 0.47±0.28 | 0.24±0.18 | 44% | n/a |
| **IFNL (IFN-λ)** | 0.35±0.22 | 0.15±0.19 | 0.14±0.10 | 0.06±0.007 | 69% | 72% |
| **IL13 (IL-13)** | 0.41±0.56 | 0.30±0.22 | 0.49±0.33 | 0.25±0.19 | 85% | n/a |
| **IFNG (IFN-γ)** | 0.30±0.35 | 0.24±0.27 | 0.17±0.13 | 0.03±0.02 | 22% | 48% |
| **IFNB (IFN-beta)** | 0.30±0.21 | 0.31±0.18 | 0.37±0.20 | 0.38±0.18 | n/a | n/a |

*** Percent recovery = (placebo − treated) / (placebo − uninfected control) × 100, using infected placebo-treated animals as 0% recovery.** Shown as n/a where the treated mean exceeded the placebo mean, or where the placebo and uninfected means did not differ in the expected direction, in which case the measure is undefined. Values are raw Ct-derived expression measurements; no housekeeping or reference gene was included in the assay. No comparison between placebo and either treated group reached statistical significance.

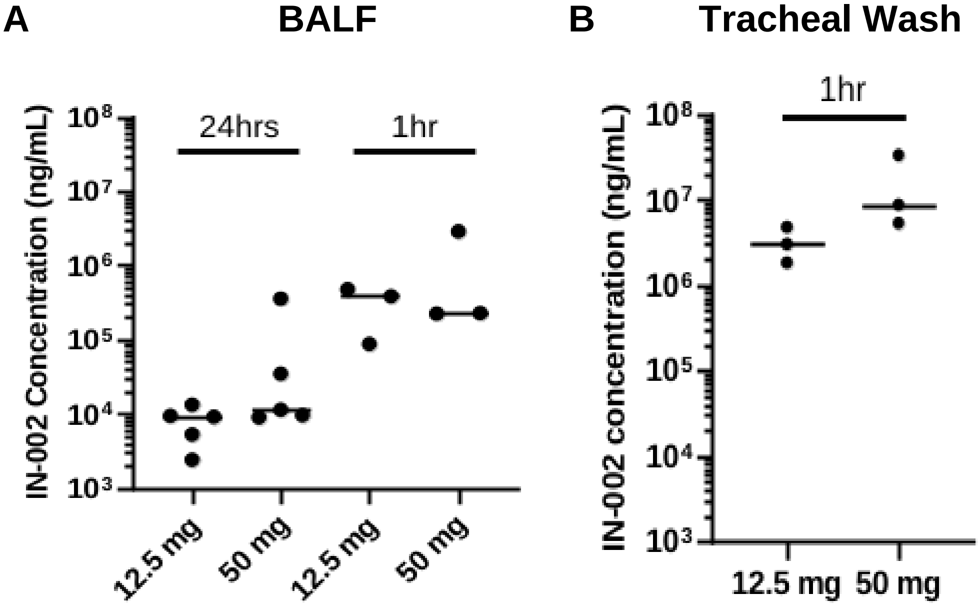


**Supplementary Figure 1.** Concentrations of IN-002 in the respiratory tract of neonatal lambs. Main-study animals received 12.5 or 50 mg per day on Days 3, 4 and 5 and were sacrificed on Day 6, 24 h after the last dose (n = 6 per group; in each group one animal returned a BALF concentration below the limit of quantitation and is not plotted). Separate PK animals received a single dose of 12.5 or 50 mg and were sacrificed 1 h later (n = 3 per group). IN-002 concentrations in **(A)** BALF and **(B)** tracheal wash, both corrected for lavage dilution using urea measured in paired BALF and terminal plasma samples. Each main-study animal contributed a single BALF sample. Each PK animal was lavaged four times, twice in the left lung and twice in the right, and is plotted as the mean of its lavages; one lavage in one 50 mg animal was below the limit of quantitation, so that animal is the mean of three. Tracheal wash was collected once per animal and only from the PK cohort, so panel B shows those six animals alone. Bars denote group medians. No lavages were excluded on the basis of recovery. Saline-treated and uninfected control animals were uniformly below the limit of quantitation and are not shown.
